# Sounds entrain non-specific parietal and frontal cortex dynamics both in wakefulness and sleep

**DOI:** 10.64898/2026.12.02.770820

**Authors:** Allan Muller, Julie Jouvion, Brice Bathellier

## Abstract

Sensory areas of the cortex are connected to frontal and parietal motor and associative areas, which tend to be activated during active reports of sensory perception. However, it is unknown whether these connections constantly transfer rich sensory information, which would contribute to perception even in passive states. Here, we used large-scale two-photon calcium imaging to characterize auditory stimulus-evoked neuronal responses in the mouse secondary motor cortex (MOs) and posterior parietal cortex (PPC) during passive listening in wakefulness and non-rapid-eye-movement (NREM) sleep. Both regions exhibited sound-evoked responses carrying little information about sound identity, owing to high trial-to-trial variability and strong overlap with spontaneous and movement-related activity. This overlap persisted during NREM sleep, though dynamics occupied a different manifold and neurons displayed increased sound-evoked suppression. Thus, in awake passive listening and sleep, sounds modulate ongoing activity in MOs and PPC populations rather than generating robust and detailed representations.

## Introduction

Feedforward propagation of sensory information in the brain does not end at sensory cortices. Sensory information percolates to higher-order areas, guiding decision-making and adapted motor commands for targeted behaviour, as shown in animal studies^[1–5]^. Moreover, several studies suggest that the effective perception of sensory stimuli in humans involves the activation of fronto-parietal areas^[6,7]^. Subjects report being able to perceive visual^[8–11]^ or auditory^[12,13]^ stimulations presented near their detection threshold when the stimulus presentations trigger all-or-none evoked responses observed with EEG^[14,9,11]^ or fMRI^[8,12]^ in associative areas (including the prefrontal cortex, the cingulate cortex or parietal and temporal areas), whereas responses to subliminal stimuli only recruits sensory cortices. The hypothesis that effective perception depends on the recruitment of this extended network is further suggested by evidence of altered intracortical connectivity in Non-rapid-eye-movement (NREM) sleep^[15,16]^. These alterations may disrupt the transmission of sensory information from primary sensory areas that still encode sensory stimuli during NREM sleep^[17–19]^, to associative areas^[20]^, thereby preventing higher-level processing required for effective perception^[21]^.

However, several questions remain unaddressed to fully specify a model in which effective perception emerges from the transmission of information from sensory to associative areas. Prior studies were restricted to few sensory stimuli^[1,4,6,8–10,13]^ or artificial brain stimulations^[15,16,20]^, thus limiting the extent to which the richness and precision of transmitted sensory information can be measured. Therefore, it remains unknown whether the recruitment of associative or motor areas during perception corresponds to the transfer of detailed information, or rather to a stimulus-dependent modulation of activity downstream of sensory cortex, e.g. to update a motor program in a goal-driven task or an internal model in a more general cognitive context. Similarly, it is unclear to what extent this transfer of information occurs in the absence of explicit tasks, which is not required for effective perception^[13]^, and how it is affected by brain states such as sleep. To answer these questions, it is required to quantify sensory representations for a large set of diverse sensory stimuli across cortical stages, with optical or electrical neural recording techniques allowing precise decoding of a rich informational content. These techniques are more commonly implemented in animal models, such as mice, in particular for optical imaging of neural activity with single neuron resolution.

In mice, visual and auditory cortices send projections to regions of the “medial network” of the neocortex that consists of the retrosplenial, anterior cingulate, orbitofrontal, supplementary motor (MOs), and posterior parietal cortex (PPC)^[22,23]^. MOs is involved in linking sensory cues with motor actions which disambiguate external cues from self-generated sounds or changes in visual field elicited by movements of the animals^[24–26]^ and exerts a causal role in sensory guided behaviour^[27–29]^. PPC is a hub for multisensory integration that has been shown to combine auditory, visual, and tactile information for decision-making^[30–33]^.

We investigated the auditory representation supported by neuronal populations in the associative areas MOs and PPC in mice passively listening to neutral artificial acoustic stimuli above detection threshold, and examined the changes occurring from wakefulness to sleep. We performed large-scale two-photon calcium imaging of neurons in awake and naturally asleep mice. We observed low amplitude sound-evoked activating responses in both MOs and PPC neuron populations in awake animals. Responses during NREM sleep changed their temporal profile in MOs and displayed increased levels of suppression in some PPC populations, but the informational content about stimulus remained identically poor. Sound-evoked response patterns were highly variable from trials to trials, closely resembled spontaneous activity patterns even in wakefulness, and could be partly explained by animal movement, which suggests that MOs and PPC neurons are unable to categorize and discriminate sounds outside of a learning or task-engaged context, and further questions the role of associative areas in sensory perception.

## Results

### Auditory responses in MOs and PPC are weak and dominated by sound intensity

To track the activity of neurons of the layer 2/3 of the MOs and the PPC, we performed local intracranial injections of adeno-associated viral vector carrying the sequence for GCaMP6s under the hSyn promoter **(Figure 1)**. Neurons successfully expressed the calcium indicator in the targeted region as revealed by brain extraction and slice imaging after the recordings **(Figure 1)**. MOs neuron ensembles were recorded with an acousto-optic two photon microscope yielding an average of 760 ± 131 identified cells per session over four planes (0.45x0.45 mm) separated by ∼50 µm across cortical depth. PPC neuron ensembles were recorded with a resonant-scanner two-photon microscope yielding an average of 770 ± 218 neurons per session over ∼1 mm² field-of-views **(Figure 1**, see methods).

**Figure 1:**
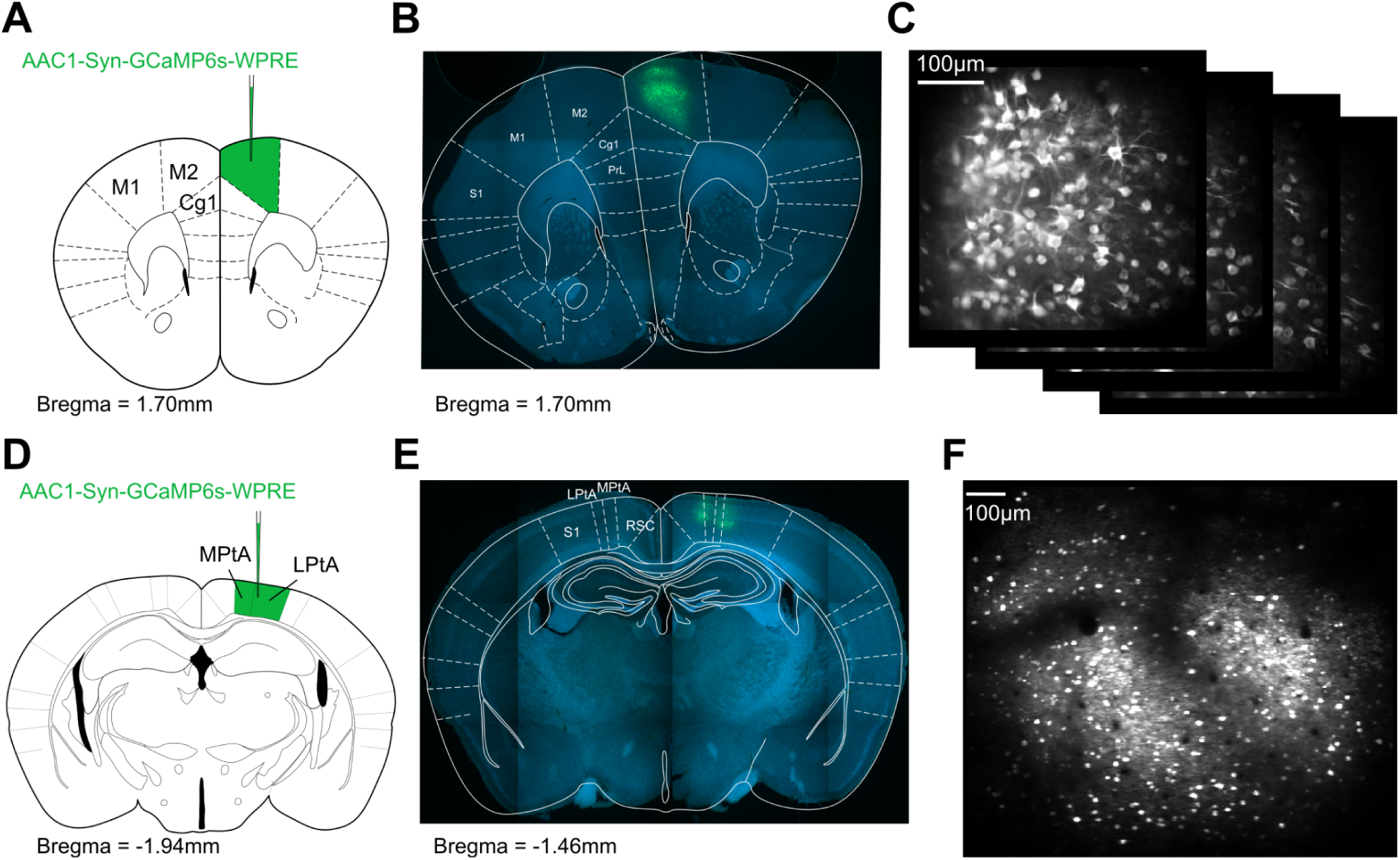
Calcium imaging recordings targeting motor secondary cortex (MOs) and posterior parietal cortex (PPC). **A)** Micro-injection sites of the viral vector transfecting the calcium indicator GCaMP6s in MOs. **B)** Injected mouse’s brain slice showing GCaMP expression in layer MOs. **C)** Example field of view for two-photon imaging in layer 2/3 MOs. Images were acquired in 4 planes of different depth simultaneously. **D)** Same as a) in MPtA and LPtA, respectively the medial and lateral divisions of PPC. **E)** Injected mouse’s brain slice showing GCaMP expression in the anterior part of PPC. **F)** Example of a large field of view for two-photon imaging of layer 2/3 PPC. Images were acquired in a single plane.

During recordings, animals were exposed to 60 different sounds ranging from simple pure tones to more complex sounds, encompassing frequency and amplitude modulations to sample an extended range of acoustic properties (see methods), and played at 60 or 80 dB SPL. For mice imaged in MOs, sounds were presented at regular intervals of 2 s while random intervals between 1.5 and 3 s separated the sounds presented to mice imaged in PPC. The neuronal population spiking activity in MOs and PPC of awake animals exhibited short to long increases lasting several seconds but did not appear locked to sound presentation events **(Figure 2A)**. Sorting the neurons with Rastermap^[34]^ did not reveal particular clusters of neurons specifically active during sound presentations, suggesting that population activity in both MOs and PPC is mildly modulated by auditory stimulations. Neurons showed nonetheless a small increase in average spiking activity during sound presentation, which was significantly different from their baseline spiking rate in PPC **(Figure 2B,C)**. These responses were however 10 times weaker than responses in the primary auditory cortex (AuCx) **(Figure 2B,C)** (AuCx: 1.8x10^-1^ ± 1.7x10^-1^ spikes/s., MOs: 9.7x10^-3^ ± 1.9x10^-2^, PPC: 2.2x10^-2^ ± 1.4x10^-2^). These excitatory responses in MOs and PPC were observed in the majority of the animals recorded, but we observed an average decrease of MOs neurons activity before sound onset, suggesting an anticipatory response to regular sound presentation. Populations of MOs neurons responded to all categories of sounds, especially to sounds with sinusoidal modulation of amplitude, complex sounds, bandpassed noises, and 16 kHz pure tones when presented at 80dB **(Figure 2E,F)**. Neurons in PPC were especially tuned to high-intensity sounds **(Figure 2F,G)**.

**Figure 2:**
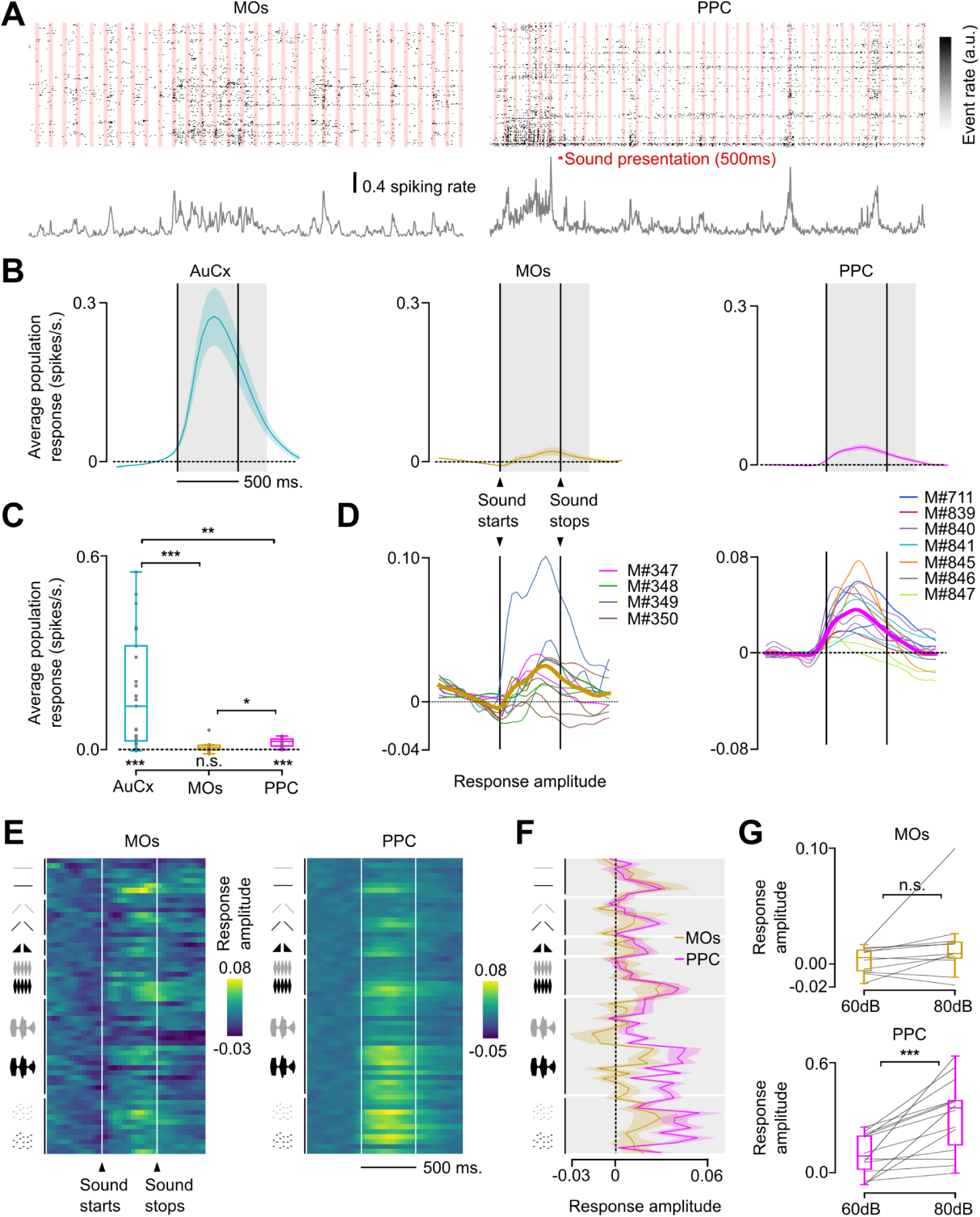
Weak sound-evoked responses in MOs and PPC of awake mice. **A)** Raster plot of neuronal population in MOs (left) and PPC (right) during a sound presentation block. The average spiking rate across neurons (bottom) did not reveal sound-locked increases in activity in any of the two structures. Sound presentations time and duration are indicated with a red vertical bar. **B)** Average sound-evoked responses across all neurons, sound presentations, and recordings in time in the auditory cortex (AuCx, left), MOs (middle), and PPC (right). The colored area is the standard error of the mean across recordings. **C)** Comparison of averaged neuronal population sound-evoked responses in the three recorded structures. MOs average response was not significantly different from baseline level (Wilcoxon paired test, p = 1.5x10^-1^, n = 11 recordings) while PPC and AuCx responses were significantly above(Wilcoxon paired test, AuCx: p = 3.0x10^-7^, n = 25 recordings ; PPC: p = 2.4x10^-4^, n = 11 recordings). PPC responses were slightly stronger than MOs responses (Mann-Whitney rank test, p = 2.7x10^-2^, MOs: n = 11 recordings vs PPC: n = 14 recordings), and AuCx neurons responses were much stronger than in MOs (Mann-Whitney rank test, p = 2.1x10^-4^, AuCx: n = 25 recordings vs MOs: n = 11 recordings) and PPC (Mann-Whitney rank test, p = 5.7x10^-3^, AuCx: n = 25 recordings vs PPC: n = 14 recordings). **D)** Temporal profile of sound-evoked responses in MOs (left) and PPC (right). Each thin solid line is from a single recording, the identity of the animal is displayed as color. Thick solid line is the average over recordings. **E)** Average temporal responses in MOs (left) and PPC (right) for every sound stimulus. Stimuli are organized by category (from top to bottom : pure tone, chirps, ramps, sinusoids, complex sounds, and white noises) and intensity (grey: 60 dB, black: 80 dB). **F)** Time-averaged response amplitude in MOs (gold) and PPC (pink) to each sound stimulus. The colored area is the standard error of the mean across recordings. **G)** Response amplitude to low (60 dB) and high (80 dB) intensity sounds were not significantly different in MOs (Wilcoxon paired test p = 5.4x10^-2^, n = 11 recordings), but responses were stronger to high intensity sounds in PPC (Wilcoxon paired test, p = 2.4x10^-4^, n = 14 recordings).

### Dynamics of sound-evoked responses differ in NREM sleep

To probe the putative changes in response to sounds during sleep, animals were allowed to naturally fall asleep during the recording session. We previously implanted electrode wires or EEG screws in frontal and occipito-parietal areas as well as an electromyogram (EMG) in the neck muscles **(Figure 3A,B)** to monitor the vigilance states of the animals. A two-steps sleep scoring algorithm^[17,35]^ revealed periods of wakefulness from elevated EMG power periods and segregated NREM sleep from REM sleep episodes based on the relative prevalence of theta and delta oscillations on the occipito-parietal derivation **(Figure 3B-D**, see methods). The same sound stimuli as presented above were randomly presented to the animals during their sleep, but REM sleep was too rare to present sounds multiple times during that state, so we focused the analysis on NREM sleep periods. We could also observe sound-evoked responses in MOs and PPC neurons during NREM sleep. MOs neurons responded with very different temporal dynamics compared to wakefulness : although the anticipatory inhibition of the population remained, the response was split in time in an early and a late component. The inhibition was prolonged until 250 ms after sound onset before the activity went back up to baseline level or above before sounds stop **(Figure 3E,F)**. The early inhibitory component affected all sound types **(Figure 3G)**. Late responses went above baseline for high intensity pure tones and amplitude modulated sounds **(Figure 3G)**, and were as strong as responses in wakefulness **(Figure 3H)**. Responses of PPC neurons on the other hand primarily resembled that in wakefulness with an increase in firing to certain high-intensity sounds **(Figure 3E)**. However, inspection of single recordings revealed a profound heterogeneity of sound-evoked responses during NREM sleep across animals. Recorded neuron populations increased their firing rate on average during sound presentation in half of the animals, but were on average suppressed in the other half **(Figure 3F)**. This observation of opposing response amplitude signs was not related to the animal’sex (Mann-Whitney rank test, p = 8.1x10 ^-2^, n = 6 recordings in female mice and n = 8 recordings in male mice). PPC is a small region just anterior to primary and secondary visual areas^[32]^, and a sign reversal of sound-evoked responses was observed between primary and secondary visual regions^[36]^. To test if the heterogeneity in the sign of population firing rates in PPC is due to the spatial location of recorded populations we mapped the sign of each neuron’s response during NREM sleep onto their imaging field-of-view **(Figure S1)**. However we observed no specific gradient in the localization of response signs, suggesting no blatant overlap between PPC and visual areas in our recordings. In one mouse, we even observed during NREM sleep overall suppression in one, and overall excitation in the other, of the two fields of views we recorded non-simultaneously and that were horizontally identical but lying 50 µm above each other **(Figure S1)**. We finally observed that excitatory responses in PPC were weaker during NREM sleep than during wakefulness **(Figure 3I)**. Taken together, these observations reveal intense changes of neuronal dynamics between wake and sleep in both MOs and PPC, which should affect the high-order processing of auditory stimulations.

**Figure 3:**
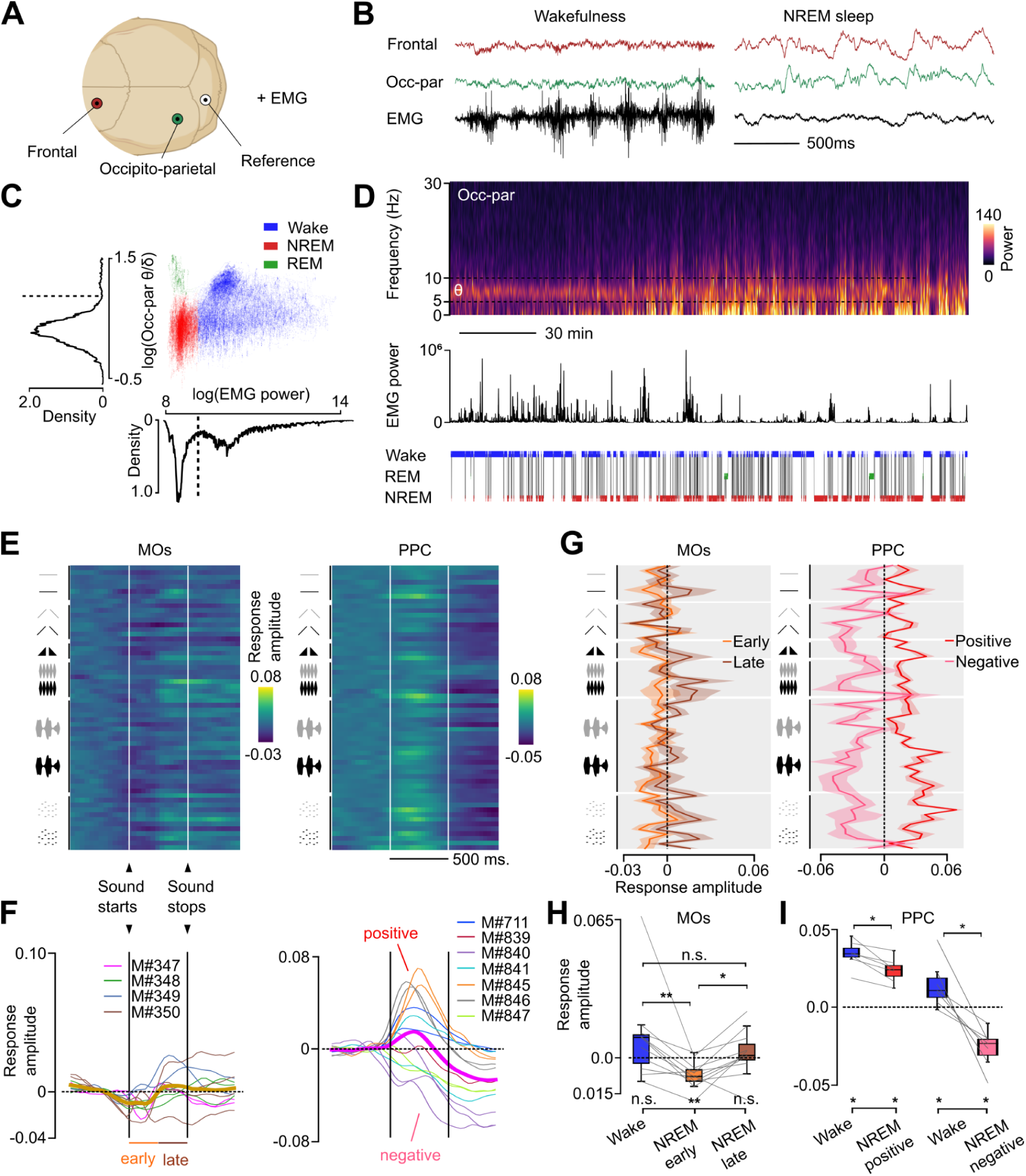
Sound-evoked responses differ in time and between animals during NREM sleep. **A)** Implantation sites of the EEG screws for sleep-scoring in PPC imaged animals. **B)** Example local field potential (LFP) recordings from the frontal, occipito-parietal derivation and from the electromyogram during wakefulness (left) and NREM sleep (right). **C)** The bimodal distribution of EMG power separates periods of sleep with low power from wakefulness with higher EMG power. The bimodal distribution of theta/delta power ratio on the occipito-parietal derivation unveils periods of NREM sleep (lower values) and REM sleep (higher values). The distribution of these variables outlines the 3 distinct arousal regimes. **D)** Occipito-parietal derivation LFP spectrogram (top), EMG power evolution (middle), and associated hypnogram resulting from the sleep-scoring for one example of an entire recording. **E)** Average temporal responses across recordings in MOs (left) and PPC (right) for every sound stimulus presented during NREM sleep. **F)** Temporal profile of sound-evoked responses in MOs (left) and PPC (right) revealed two distinct temporal components in MOs responses: an early negative component < 250 ms after sound onset and a late positive one between 250 and 500 ms during NREM sleep but not in PPC. Responses from single recordings of each animal (thin colored lines) revealed positive responses in half the animals and negative responses in others during NREM sleep. Thick solid line is the average across recordings. **G)** Averaged response amplitude to every sound stimulus during NREM sleep. Early responses in MOs (left) were slightly negative while late responses were close to baseline for all sound types. PPC responses were positive or negative depending on the animal but the sign was consistent across sounds. The colored area is the standard error of the mean across recordings. **H)** The early NREM sleep responses in MOs were significantly negative (Wilcoxon paired test, p = 4.88x10^-3^, n = 11 recordings) and more negative than wake (Wilcoxon paired test, p = 2.0x10^-3^, n = 11 recordings) and late responses (Wilcoxon paired test, p = 1.4x10^-2^, n = 11 recordings). Late responses were not different from zero (Wilcoxon paired test, p = 2.75x10^-1^, n = 11 recordings), and therefore no different from wake responses (Wilcoxon paired test, p = 3.2x10^-1^, n = 11 recordings). **I)** For PPC imaged animals, average sound responses were positive during both wake (Wilcoxon paired test, p = 1.56x10^-2^, n = 14 recordings) and NREM sleep (Wilcoxon paired test, p = 1.56x10^-2^, n = 14 recordings) but sleep responses were lower (Wilcoxon paired test, p = 1.56x10^-2^, n = 14 recordings). The others animals exhibited positive responses while awake (Wilcoxon paired test, p = 3.12x10^-2^, n = 14 recordings) and significantly more suppressed (Wilcoxon paired test, p = 1.56x10^-2^, n = 14 recordings) responses during NREM sleep below baseline level (Wilcoxon paired test, p = 1.56x10^-2^, n = 14 recordings).

### Sound-evoked responses in MOs and PPC are highly non-specific and non-systematic

After demonstrating the existence of sound-evoked responses in MOs and PPC, we examined to which extent they provide specific information about each sound stimulus. We first plotted single-trial sound-evoked population responses of AuCx, MOs, and PPC during wakefulness after dimensionality reduction with principal component analysis **(Figure 4A)**. AuCx activity formed distinct clusters in the neural state space that reflected the different sound categories in our dataset, but all sound categories were clustered together in MOs and PPC activity, suggesting an apparent inability of these regions to perform category discrimination.

**Figure 4:**
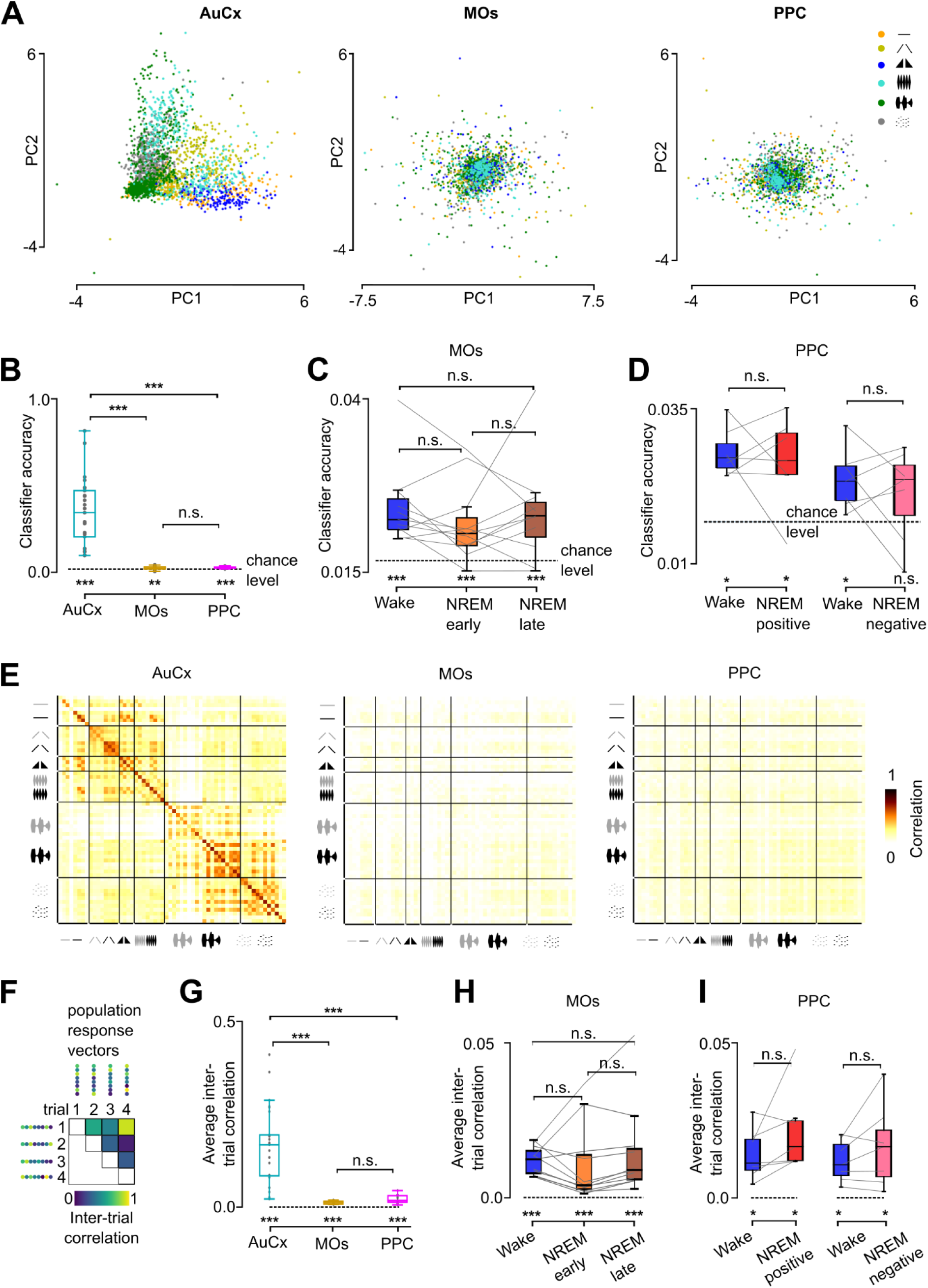
Sound evoked population responses in MOs and PPC are unstructured and unreliable. **A)** Principal component Analysis (PCA) projections of single-trial time averaged sound-evoked activity unveil a geometrical organization of sound category (displayed in distinct colors) in AuCx but not in MOs nor PPC. **B)** Linear support vector classifiers trained to decode sound identity from single-trial time averaged neuronal population activity performed over chance in AuCx (Wilcoxon paired test, p = 6.0x10^-8^, n = 25 recordings), MOs (Wilcoxon paired test, p = 9.77x10^-4^, n = 11 recordings), and PPC (Wilcoxon paired test, p = 2.4x10^-4^, n = 14 recordings), but AuCx neurons allowed classification performance way above that of MOs (Mann-Whitney rank test, p = 2.5x10^-6^, AuCx: n = 25 recordings vs MOs: n = 11 recordings) and PPC (Mann-Whitney rank test, p = 3.2x10^-7^, AuCx: n = 25 recordings vs PPC: n = 14 recordings) neurons, which accuracy was equally low (Wilcoxon paired test, p = 3.4x10^-1^, MOs: n = 11 recordings vs PPC: n = 14 recordings). **C)** Sound classification accuracy from MOs neuronal early and late responses during NREM sleep was also above chance level (Wilcoxon paired test, early: p = 2.93x10^-3^ ; late: p = 4.88x10^-3^, n = 11 recordings) and did not differ from wakefulness (Wilcoxon paired test, early: p = 1.2x10^-1^ ; late: p = 3.7x10^-1^, n = 11 recordings). **D)** Classifier accuracy was not significantly different if trained from awake PPC responses or NREM sleep responses, should the animal exhibit positive (Wilcoxon paired test, p = 8.1x10^-1^, n = 14 recordings) or negative responses (Wilcoxon paired test, p = 5.8x10^-1^, n = 14 recordings) during NREM sleep. **E)** Similarity matrices show a strong decorrelation between pairs of sound population response patterns both in MOs (middle) and PPC (right) but not AuCx (left). Note that values on the diagonal reflect the correlation of response patterns averaged over two halves of trials for the same sound. **F)** Schematic of the response pattern reproducibility metric : the reproducibility level of the population response for a given sound is the average of all the pairwise correlations of the population patterns evoked by single presentations of that sound. **G)** Reproducibility levels of population response patterns are above chance level in AuCx (Wilcoxon paired test, p = 5.96x10^-9^, n = 25 recordings), MOs (Wilcoxon paired test, p = 9.77x10^-4^, n = 11 recordings) and PPC (Wilcoxon paired test, p = 1.22x10^-4^, n = 14 recordings), but were much stronger in AuCx than MOs (Mann-Whitney rank test, p = 2.5x10^-6^, AuCx: n = 25 recordings vs MOs: n = 11 recordings) and PPC (Mann-Whitney rank test, p = 2.0x10^-6^, AuCx: n = 25 recordings vs PPC: n = 14 recordings), which responses reproducibility was equally low (Mann-Whitney rank test, p = 5.2x10^-2^, MOs: n = 11 recordings vs PPC: n = 14 recordings). **H)** Reproducibility of MOs NREM sleep responses was not different from wakefulness (Wilcoxon paired test, early: p = 3.7x10^-1^ ; late: p = 7.0x10^-1^, n = 11 recordings). **I)** Reproducibility of PPC NREM sleep responses was not different from wakefulness (Wilcoxon paired test, positive: p = 7.8x10^-2^ ; negative: p = 4.7x10^-1^, n = 14 recordings).

To further evaluate whether neural population activity could distinguish individual sounds in MOs and PPC, we trained linear classifiers to decode sound identity from the elicited neuronal population patterns. Classification accuracy was barely above chance level for all recorded MOs and PPC neuronal populations **(Figure 4B)**. The average classification accuracy was more than 10 times lower than when decoded from AuCx neurons (AuCx: 0.35 ± 0.19, MOs: 2.4x10^-2^ ± 5.4x10^-3^, PPC: 2.5x10^-2^ ± 4.2x10^-3^) for a similar number of neurons highlighting a poor stimulus-related informational content encoded by MOs and PPC neuronal activity. We also trained decoders onto sound-evoked NREM sleep responses and concluded that classification accuracy was equally low than in wakefulness **(Figure 4C,D)**, and did not vary between the early and late components of MOs responses **(Figure 4c)**, nor between animals with positive and negative NREM sleep responses **(Figure 4D)**.

The inability of classifiers to discriminate sounds suggests that distinct sounds produce highly similar response patterns in MOs and PPC. To test this prediction, we plotted representation similarity analysis matrices comparing trial-averaged patterns across all pairs of sounds **(Figure 4E)**. Surprisingly, all pairs of sound-evoked patterns were barely correlated, especially compared to AuCx patterns where classification is possible, meaning that previously observed classification errors cannot be explained by stereotypical responses across sounds in MOs and PPC. This observation also replicated with NREM sleep responses **(Figure S2)**. To ensure that correlation values were not biased by non-auditory neurons, we implemented three different criteria for selecting auditory responsive neurons. Restricting the analysis to these neurons did not change the observation either **(Figure S3)**. More interestingly, pattern correlations between trials for a given sound (in the diagonal of the matrices) did not appear stronger than correlations across sounds, suggesting that response patterns strongly varied on a trial-to-trial basis.

We therefore quantified the trial-to-trial reproducibility of response patterns by computing the average correlation across all pairs of single-trial patterns for a given sound **(Figure 4F)**. Wakefulness population responses reproducibility in MOs and PPC were barely above chance level, and 10 times inferior than in AuCx (AuCx: 0.16 ± 0.10, MOs: 0.012 ± 0.0042, PPC: 0.021 ± 0.011) **(Figure 4G)**. Reproducibility remained equally low during NREM sleep. We concluded that MOs and PPC neurons alone do not have the ability to support discrimination and recognition of a rich set of sounds in passive listening because distinct sounds did not produce reproducibly distinct population patterns.

### Sound-evoked and spontaneous activity patterns live in overlapping subspaces

To better understand the content of sound-evoked responses in the MOs and PPC, we isolated and compared the neural activity subspaces corresponding to the activity recorded during sound stimulation (sound-evoked) and during prolonged silence (spontaneous) in wakefulness and NREM sleep. We used a cross-validated version of principal components analysis (PCA) to determine the dimensions of neural population activity that are necessary to decompose spontaneous and evoked activity, excluding dimensions which do not contribute to the decomposition above a chance level measured from data shuffling **(Figure 5A)** (see methods). Subspaces of MOs neuronal activity typically required about 100 to 150 dimensions to be described whereas less than 50 dimensions were enough for PPC neurons (**Figure 5B)**. These subspaces captured about 30 to 45 % of the total amount of neuronal activity variance in MOs and about twice less in PPC **(Figure 5C)**, the rest of the variance corresponding to activity variations that are non-coordinated across neurons and to measurement noise. The discrepancies in dimensionality and signal fraction cannot be explained by a difference in the number of neurons sampled in the two structures which were comparable (see above). They indicate that MOs activity was richer than PPC activity in the passive behavioral context of our experiments. We observed a significant increase of the richness of spontaneous activity in NREM sleep compared to wakefulness in MOs. This was not observed in PPC where the richness of evoked activity decreased significantly from wake to sleep **(Figure 5C)**.

**Figure 5:**
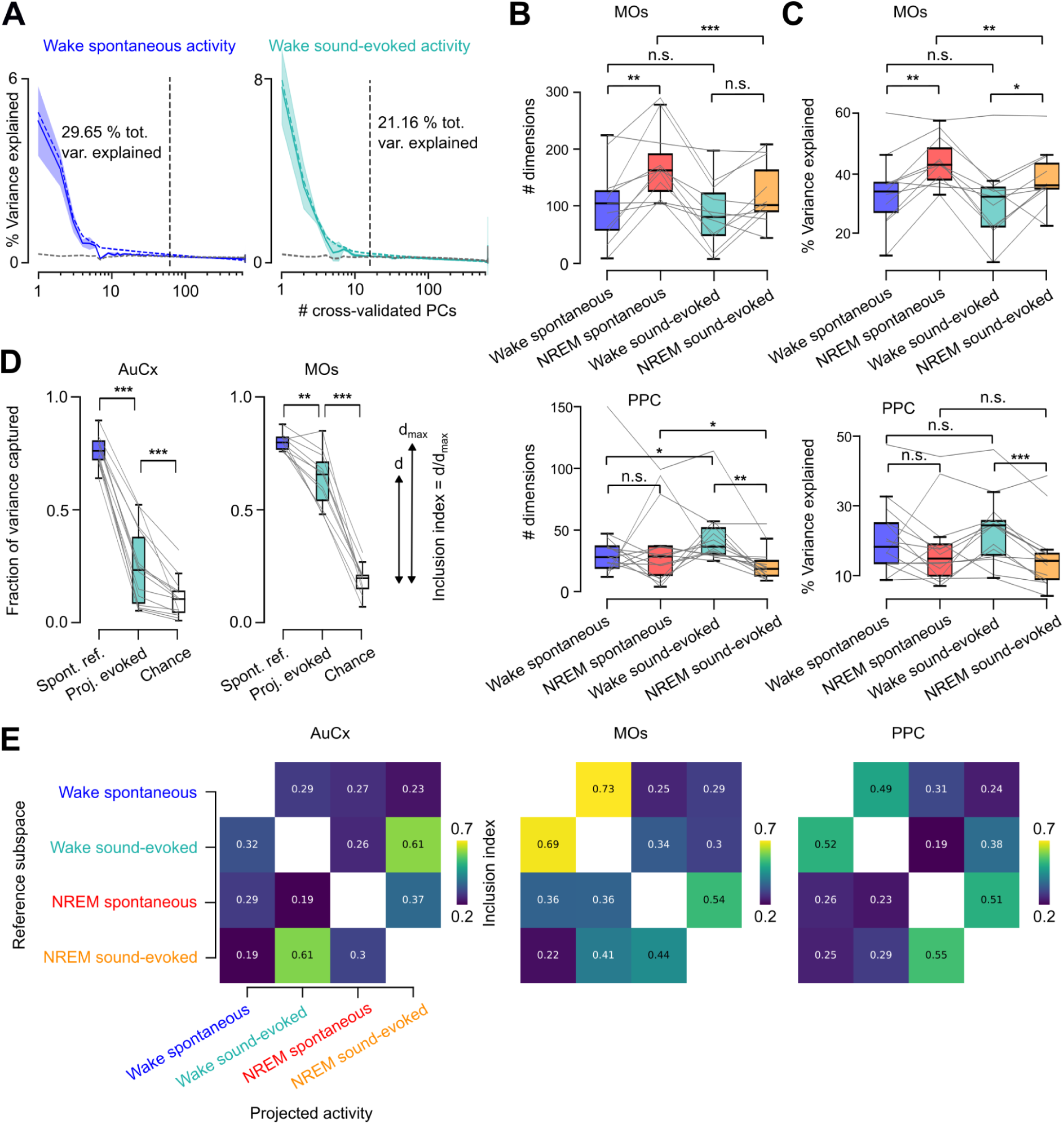
Sound-evoked activity in MOs and PPC recruits spontaneous activity patterns. **A)** Scree plot from PCA (dashed) and cross-validated PCA (solid line, see methods) performed on MOs spontaneous activity and on sound-evoked activity during wakefulness. The number of dimensions used to describe each subspace was taken as the number of principal components (black vertical dashed line) that capture more variance than expected by chance (grey horizontal dashed line). **B)** Number of components defining the subspace of significant co-activity between neurons for each condition : spontaneous, sound-evoked, wake and NREM sleep. MOs activity subspaces needed ∼100 - 150 dimensions to be described (top) while PPC could be described with less than 50 dimensions. **C)** Amount of variance captured in the defined subspaces. Our subspace definition captured about 40% of the total variance in MOs (top), with NREM sleep activity being better captured than wakefulness activity (Wilcoxon paired test, spontaneous: p = 4.9x10^-3^; sound-evoked: p = 2.4x10^-2^, n = 11 recordings). Defined subspaces captured about 15-20% of total variance in PPC activity with sound-evoked wakefulness activity being better captured than sound-evoked NREM sleep activity (Wilcoxon paired test, p = 8.5x10^-4^, n = 14 recordings). **D)** Fraction of variance captured from the awake sound-evoked activity projected in the awake spontaneous activity subspace is much higher in AuCx (left) than in MOs (right). Variance in the projection over chance level (Wilcoxon paired test, AuCx: p = 1.2x10^-4^, n = 25 recordings ; MOs: p = 9.8x10^-4^, n = 11 recordings) indicates shared variance between subspaces, but not a total inclusion of sound-evoked activity in the spontaneous subspace as variance in the projection is lower than the expected maximum (Wilcoxon paired test, AuCx: p = 1.2x10^-4^, n = 25 recordings ; MOs: p = 2.0x10^-3^, n = 11 recordings). The amount of subspace overlap is expressed as the inclusion index. **E)** Subspace inclusion matrices recapitulating how neuronal activity subspaces are included into others for all pairs of conditions in AuCx (left), MOs (middle), and PPC (right).

In all cases, the sound-evoked and spontaneous activity subspaces had a similar number of dimensions, suggesting that they could largely overlap. To evaluate the level of similarity between subspaces, we computed the fraction of variance of a neural activity period that can be explained by the subspace of another period (fraction of variance accounted for, see methods). For example, we projected sound-evoked activity during wakefulness into the subspace of awake spontaneous activity to compare their similarity levels in AuCx and MOs. A significant part of the variance was explained over chance level **(Figure 5D)**, suggesting that these subspaces are not completely orthogonal to each other, and a significant part of the variance remained to be explained implying that the sound-evoked subspace is not completely included into the spontaneous subspace in both AuCx and MOs **(Figure 5D)**. However, the amount of variance captured was clearly higher in MOs than in AuCx **(Figure 5D)** implying that the sound-evoked and the spontaneous regimes of activity are close to each other in MOs but not in AuCx. We then computed an inclusion index to quantify the proportion to which a subspace is included into another **(Figure 5D)**, and applied it to all pairs of subspaces we defined **(Figure 5E)**. We noticed that the subspaces that were the most reciprocally included into each other in MOs and PPC were the sound-evoked and spontaneous subspaces within a similar vigilance state **(Figure 5E)**, whereas they were very dissimilar in AuCx as previously reported^[17]^. These results suggest that the sound-evoked responses patterns are partially similar to activity patterns generated spontaneously in the absence of sounds. So contrary to AuCx, neuronal population dynamics in MOs and PPC may not provide substantial information to distinguish sound-evoked from ongoing spontaneous activity. To disambiguate whether spontaneous patterns observed during sound presentations are actively recruited by the sounds or simply occurring by chance, we repeated this analysis after averaging sound-evoked activity across sound presentations. Such trial-averaged sound-evoked activity could be explained by very few dimensions in both wakefulness and sleep in all the three recorded structures (MOs wakefulness: 12.75 ± 6.84, MOS NREM sleep: 11.00 ± 11.62, PPC wakefulness: 8.57 ± 3.98, PPC NREM sleep: 5.00 ± 3.05, AuCx wakefulness: 13.72 ± 7.94, AuCx NREM sleep: 11.44 ± 6.06, **Figure S4A**), but while the proportion of total variance captured in these so-defined subspaces approached 20 % in MOs (wakefulness: 25.30 ± 7.11 %, NREM sleep: 17.83 ± 10.64 %) and PPC (wakefulness: 18.13 ± 8.43 %, NREM sleep: 19.27 ± 8.80 %), it exceeded 50 % in AuCx (wakefulness: 57.13 ± 18.16 %, NREM sleep: 50.72 ± 17.47 %, **Figure S4B**), demonstrating that the reduction of the number of components can not be held accountable for a loss of relevant stimulus-related variance. The inclusion indices between spontaneous and trial-averaged sound-evoked activity dropped in MOs and PPC **(Figure S4C)**, suggesting that the previously observed spontaneous/sound-evoked activity similarity in these regions originates from a contamination of spontaneous dynamics during sound presentation independent between trials, rather than evoked responses that take the shape of spontaneous patterns. Interestingly, the low inclusion levels between wakefulness and NREM sleep subspaces **(Figure 5E)** indicate that both sound-evoked and spontaneous neuronal population patterns are strongly state-dependent in both MOs and PPC. This contrasts with AuCx where the spontaneous activity subspaces are very different across wakefulness and NREM sleep, while the sound-evoked subspaces remain very similar across both states, supporting the maintenance of sensory processing during sleep^[17]^.

### Sounds induce motor activity both during wakefulness and NREM sleep that participates in neuronal responses

If sound responses in MOs and PPC do not precisely encode sensory features, it is possible that these responses reflect indirect consequences of sound presentation. Because MOs integrates voluntary motor commands^[24–26]^ and PPC modulates sensory processing with locomotion signals^[37]^, sound responses in these regions may reflect the movements of the animals elicited by sound stimulations. Animals were implanted with electrode wires in the neck muscles allowing us to detect motor activity in a broad manner. We computed the power in the EMG high-frequency band (50 - 300 Hz) and used it as a proxy for animal movements. We observed increases in muscular activity locked to sound presentations during wakefulness that were weaker but still present during NREM sleep **(Figure 6A)**. These motor potentials were stronger for sounds at 80 dB than 60 dB SPL **(Figure 6A)**. To investigate the contribution of animal behavior onto MOs and PPC neuronal activity, we trained linear regression models to predict the activity trace of each single neuron from EMG power and eye pupillary dynamics when available across the full recording duration **(Figure 6B)**. This regression took into account lags between neural and motor activity over a -300 to +300 ms range. We quantified fit performance with the R² score and observed overall very low prediction accuracy of recording-long neuronal activity traces in MOs (0.014 ± 0.010) and PPC (0.020 ± 0.018) from EMG power **(Figure 6C)**. Allowing the linear model to also leverage pupillary dynamics for PPC neurons prediction modestly increased performance (0.037 ± 0.015, **Figure 6C**). These results suggest that only a small fraction of neuronal activity in MOs and PPC can be explained by behavioral correlates. However, we tested whether this small fraction would be sufficient to explain neuronal sound-evoked responses. We subtracted the model predictions from the original neuronal traces to compute the residual activity traces, deprived of the behavior-dependent component **(Figure 6B)**, and examined the resulting activity locked around sound presentations during wakefulness **(Figure 6D-G)**. We observed weak sound-evoked responses in the behavior subtracted residual traces in MOs and PPC **(Figure 6D,E)**. No particular stimulus-specific tuning emerged apart from a preference of PPC residual responses to high-intensity sounds mirroring the above-mentioned tuning of the original responses **(Figure 6D,F**, **Figure 2E)**. The amplitude of residual sound-evoked responses were weaker than their original counterparts in both MOs and PPC **(Figure 6G)**, but were significantly different from baseline in PPC at least, suggesting that a significant part, but not all, of the actual neuronal sound-evoked responses could reflect neural activity accompanying animal behavioral reactions that are triggered by sounds.

**Figure 6:**
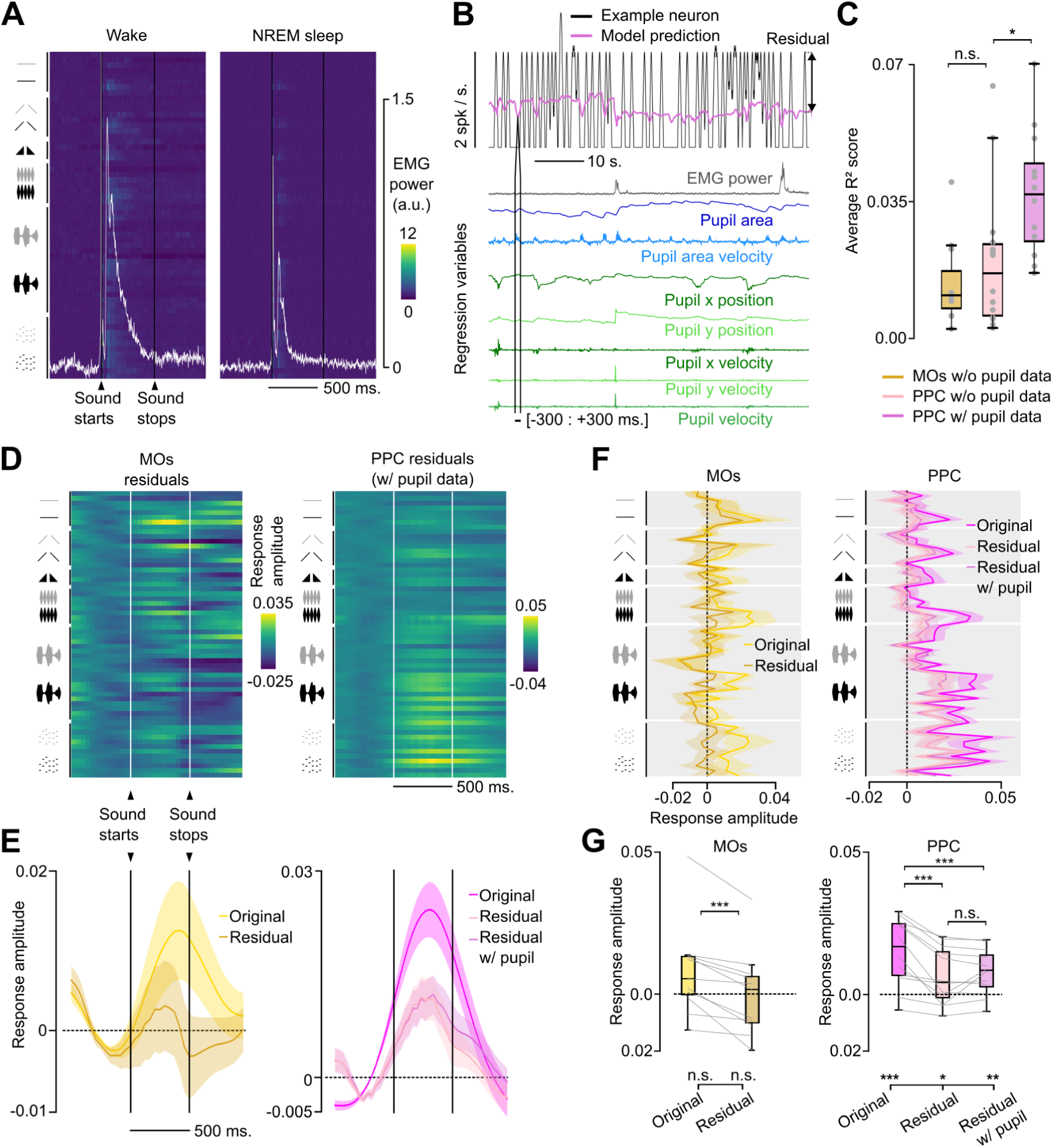
Sound-evoked responses are partly explained by animal movements. **A)** Trial averaged EMG power changes during sound presentation during wakefulness and NREM sleep in an example recording. The EMG response is displayed in color for each different sound stimuli, the white trace is the average over sounds. Gray symbol denote 60 dB SPL stimuli, black symbol 80 dB SPL. **B)** Example prediction of a single neuron activity trace from the linear combination of several behavioral variables, including EMG power and eye pupil dynamics, within a ±300 ms window centered on predicted time points. The residual is the difference between the true neuronal activity and the prediction. **C)** Prediction accuracy R² scores of the linear regression models averaged over predicted neurons. Prediction accuracy from EMG power only was comparably low for MOs and PPC neurons (Mann-Whitney rank test, p = 7.2x10^-1^, MOs: n = 11 recordings; PPC: n = 14 recordings), but adding pupil dynamics slightly increased prediction accuracy for PPC neurons (Mann-Whitney rank test, p = 1.7x10 ^-2^, without pupil dynamics: n = 14 recordings; with pupil dynamics: n = 12 recordings). **D)** Average time course of the behavior subtracted residual activity in MOs (left) and PPC (right) in response to every sound stimulus presented during wakefulness. **E)** Average time course across all sounds presented of the original neuronal activity and the behavior subtracted residual activity in MOs (left) and PPC (right) during wakefulness. The colored area denotes the standard error of the mean across recordings. **F)** Time-averaged response amplitude of the original neuronal activity and the behavior subtracted residual activity in MOs (left) and PPC (right) to each sound stimulus. The colored area is the standard error of the mean across recordings. **G)** The averaged sound-evoked response amplitude of the behavior subtracted residual activity in MOs neurons during wakefulness was not significantly different from baseline (Wilcoxon paired test, p = 7.00x10^-1^, n = 11 recordings) but decreased compared to the original response level (Wilcoxon paired test, p = 9.8x10^-4^, n = 11 recordings). Response amplitude of the residual activity in PPC was also weaker than original responses (PPC original responses vs. after subtraction of EMG power prediction: Wilcoxon paired test, p = 4.9x10^-4^, n = 14 recordings, PPC original responses vs. after subtraction of EMG power and pupil dynamics prediction: Wilcoxon paired test, p = 4.9x10^-4^, n = 12 recordings) and remained over baseline level (residual from EMG power prediction only: Wilcoxon paired test, p = 3.53x10^-2^, n = 14 recordings; residual from EMG power and pupil dynamics prediction: Wilcoxon paired test, p = 9.28x10^-3^, n = 12 recordings). Adding pupil dynamics to the prediction model did not affect residual response amplitude (Wilcoxon paired test, p = 9.1x10^-1^, n = 12 recordings).

## Discussion

We monitored sound-evoked and spontaneous population activity of PPC and MOs in the awake and NREM sleep state in head-fixed mice during passive listening. Our results show that weak but significant sound evoked responses are present during both NREM sleep and the awake state, as measured from the trial-averaged activity of recorded neural populations. These observations corroborate earlier observations of auditory responses in MOs^[25]^ and in PPC. These responses are expected from the input connections received by these regions from the AuCx in mice^[22,23]^, although to the best of our knowledge, there is, to date, no evidence supporting the causal role of connections from the AuCx in sound driven activity in these areas. The auditory cortex projects to a large number of cortical areas, but only a fraction of these projections have been causally manipulated. A number of studies have focused on AuCx projections to the primary visual cortex (V1) in the mouse. They show that inactivation of the AuCx abolishes positive and negative modulations of V1 ongoing activity or of V1 responses to visual stimuli occurring coincidently to loud sound onsets^[38,39,36]^. Two recent studies have shown that sounds elicit two types of responses in V1^[40,41]^: short latency activity which is abolished by auditory cortex inactivation, and longer latency activity which is not sensitive to silencing of AuCx to V1 connections and is highly correlated to sound-triggered motor activity of the animal. Hence, only a fraction of sound-evoked activity in areas targeted by AuCx is actually driven by AuCx inputs. Our observation that sound-evoked activity in PPC and MOs contains little information about sounds may have a similar cause. As in these earlier studies, we observe motor activity that is evoked by sounds and our regression analysis suggests that neural activity correlated primarily to motor movement in a significant component of the sound-evoked neuronal responses in MOs and PPC (**Figure 6**).

In line with our observation, there is presently no strong evidence for a detailed transfer of auditory information in V1. Pure tone tuning has been sporadically reported in V1 neurons but without in-depth sound identity decoding analysis^[42]^. Our results also show tuning to particular sounds against others (**Figure 2**), but this mostly reflects a preference of the whole PPC or MOs populations to the most salient sounds. This tuning does not convert into robust discrimination between many sounds on the single trial basis as in AuCx (**Figure 4**). Similarly, sound-driven modulations in V1 are much stronger for loud than for quiet sounds^[36]^ although the AuCx itself shows little preference for loud compared to more quiet sounds. Together, our observations indicate that sound information reaching a non-auditory cortical area targeted by the AuCx can be heavily selected and does not necessarily reproduce the structure of representations observed in AuCx.

Several alternative mechanisms could explain the absence of detailed auditory information in the MOs and PPC. The first possibility could be that auditory projections to these regions are too weak to channel effectively this information in the layer 2 and 3 of MOs and PPC which were the focus of this study. In this case, sound-driven activity would be channeled by secondary pathways (e.g. thalamic) that broadcast information about sound-triggered behavior (**Figure 6**). The second possibility is that AuCx projections to PPC and MOs could be originating from a very broadly tuned population of neurons, which carry much less information about sound features than narrowly tuned neurons. There is a large heterogeneity of tuning profile in the AuCx^[43–46]^, which is compatible with this possibility. However, this model does not explain in itself the low reliability of sound-driven activity in PPC and MOs which we observe in this study (**Figure 4**). To the best of our knowledge, neurons in AuCx were not reported to display unreliable responses. One possibility to explain this is that broadly tuned activity produces responses in PPC and MOs networks heavily dominated by on-going dynamics which would be the source of response variability. In line with this view, our analysis of sound-evoked and spontaneous activity subspace in PPC and MOs suggests a strong superposition of on-going activity with sound inputs in these regions. A third alternative could be that AuCx sends functionally diverse projections to the PPC and MOs but that convergent connectivity patterns or winner-take all dynamics in PPC and MOs average out the specificities of these inputs. As for the two other possible models, the dominance of dynamics that are not driven by sounds, externally imposed by behavioral signals or internally imposed by on-going local dynamics would explain the high variability of PPC and MOs activity during sound presentations.

What is the role of sound-evoked activity changes in the PPC and MOs? Our experiments were motivated by the hypothesis that this activity would represent a transfer of information supporting the integration of sound information downstream of the auditory cortex for cognitive processing^[25,28,30,47,33]^, which would be absent in sleep. Our observations do not fully align with this view, because they are not compatible with the transfer of precise information from AuCx to PPC or MOs. This result may be due to the absence of behavioral meaning in sounds of our experimental protocol, apart from the reflex-like muscular responses that have been reported in wakefulness^[40,48]^ and which we also observe in sleep (**Figure 6**). In behavioral tasks involving sound-driven, learnt motor decisions and short-term planning, the PPC and MOs encode future decisions driven by sensory stimuli^[49,50]^. This activity may correspond to context-dependent task-specific representations built in these cortical regions based on the otherwise mostly subthreshold sensory input information^[51]^. It is not precisely known to which extent these task-specific representations carry detailed sound information as in AuCx or are only representations of a low dimensional space of choices.

Our study shows the existence of sound-evoked activity in PPC and MOs both in wakefulness and NREM sleep, but that many aspects of these responses differ across the two states. In NREM sleep, like in wakefulness, we observed a large overlap of spontaneous and evoked population activity. The difference between trial-averaged sound responses across the two states suggest a dynamical interaction between spontaneous and evoked activity which changes with the arousal state. Multiple scenarios are possible. If sound responses reflect mainly behavioral activity triggered by sounds, the type of movements elicited by sounds^[52]^, or the coupling between behavioral and brain activity may change during sleep. The typical immobility of animals during sleep^[53]^ and the periodic fluctuations of pupil diameter in NREM sleep^[54]^ are examples of spontaneous behaviours that are not observed in wakefulness. This raises the question of how these variables are specifically related to neuronal activity during sleep. If sound responses reflect mainly a local interaction between PPC and MOs activity and AuCx inputs in these areas, the modified responses observed in sleep would reflect important changes in this interaction. This is consistent with the breakdown of long-range cortico-cortical communication during slow-wave sleep^[15]^ that particularly affects functional connectivity of frontal, cingulate, and parietal cortical areas in humans^[55,56]^. The resulting isolation of cortical regions^[57]^ would lead to disrupted input drives to MOs and PPC local neuron circuits, hence strongly modifying their dynamics and spontaneous firing. Alternatively or additionally, the shift of cortical neurons to a bistable regime during NREM sleep^[58]^ would affect spontaneous firing. Sensory inputs from the AuCx may trigger a down-state^[59,60]^ echoing the sound-evoked suppression we observed in MOs and in PPC for half the animals during NREM sleep (**Figure 3**) as a mechanism of selective suppression of irrelevant inputs to protect sleep.

## Material and methods

### Animals

Seven male and three female C57BL/6 mice were used for experiments, all aged between 8 to 24-week-old, and had not undergone any other procedure before. Animals were housed in groups of two to four in controlled temperature and humidity conditions (21-23°C, 45-55% humidity), were maintained on a 12h light-dark cycle, and had *ad libitum* access to food, water, and enrichment (wooden logs, cotton bedding). All experiments were conducted during the light phase. All procedures were carried out in accordance with the French Ethical Committees #89 (authorization APAFIS#27040-2020090316536717 v1).

### Surgery

Mice were injected with buprenorphine (Vetergesic, 0,05-0,1 mg/kg) 30 min prior to surgery. Surgical procedures were carried out using 3.5% isoflurane for induction delivered in an airtight box, and were maintained at 1-2% isoflurane via a mask for the rest of the procedure. After induction, mice were kept on a thermal blanket during the whole procedure and their eyes were protected with Ocrygel (TVM Lab). Lidocaine was injected under the skin of the skull 5 minutes prior to incision.

For calcium imaging, a 3 to 5 mm diameter circular craniotomy was performed above the posterior parietal cortex (PPC, 7 animals, 4 males and 3 females) or the motor secondary cortex (MOs, 4 animals, all males). Three to five injections of 150 to 200 nl of AAV1.Syn.GCaMP6s.WPRE (Vector Core, Philadelphia, PA; 10^13^ viral particles per ml; used diluted 30x) were carried at 2 nl/s with pulled glass pipettes at a depth of 250 to 300 µm. Coordinates of injection sites are available in Table 1. The craniotomy was sealed with a circular glass coverslip. The coverslip and head-post for head-fixation were fixed to the skull using cyanoacrylate glue (3M Vetbond^TM^) and dental cement (Super-Bond, Sun Medical, Japan).

**Table 1.** Coordinate of GCaMP6s cortical injection sites.

|  | Antero-posterior | Medio-lateral | Volume |
|---|---|---|---|
| MOs | 2.30 mm | 0.40 mm | 150 nl |
|  | 2.05 mm | 0.65 mm | 150 nl |
|  | 1.80 mm | 0.40 mm | 150 nl |
|  | 1.55 mm | 0.65 mm | 150 nl |
|  | 1.30 mm | 0.40 mm | 150 nl |
| PPC | -1.70 mm | 1.10 mm | 200 nl |
|  | -1.90 mm | 1.10 mm | 200 nl |
|  | -1.90 mm | 1.60 mm | 200 nl |

For local field potential recordings, mice with the optical window over MOs were chronically implanted with coated tungsten (.002” bare, .0040” coated) wires intracranially the dorsal hippocampus Hpc (centered on Bregma; A/P: -2.2mm, M/L: -1.7mm, D/V: 1.3mm), and two of these animals also received such wires in the left or right primary auditory cortex AC (centered on Bregma; A/P: -2.5mm, M/L: +/-3.75mm, D/V: 1.25mm), similarly as in Muller, et al., 2025 ^[17]^. Electrode implantation was carried out with a motorized stereotactic arm (StereoDrive, Neurostar, Tubingen, Germany). The same coated tungsten wires were also inserted at the surface of the cerebellum for ground and references, and silver wires (.005” bare, .0070” coated) were wrapped around the dorsal neck muscles for electromyography. All electrodes wires were pinned to 16 channels EIB (Omnetics, Minneapolis, MN) fixated on the skull of the animal with dental cement (Super-Bond, Sun Medical, Japan). Mice with the optical window over PPC were implanted with EEG screws on the skull at the surface of the cortex in frontal position (centered on Bregma; A/P: -2mm, M/L: -2mm), occipito-parietal position (centered on Bregma; A/P: -3.5mm, M/L: -2.5mm) ^[61]^, and over the cerebellum for ground and reference. Stainless steel wires (.003” bare, .0055” coated) were trapped under the screws and soldered to a miniature 8 pin implant (Antelec, France) that was cemented on the skull of the animal with dental cement (Super-Bond, Sun Medical, Japan).

After surgery, mice received a 30% glucose solution, and metacam (1 mg/kg) through subcutaneous injection. Mice had metacam delivered via their drinking bottle in their home cage every day for five days following the surgery. Mice were allowed to recover for a week prior to any further manipulation.

### Two-photon imaging

Calcium imaging was performed on mice with a cranial window over MOs using a custom two-photon microscope (AODScope, Karthala Systems, Paris, France) equipped with an acousto-optic-deflector scanner combined with a pulsed laser (MaiTai-DS, SpectraPhysics, Santa Clara, CA) set at 920 nm. We used a 16x Nikon CFI LWD water dipping objective (MRP07220), which provided a field of view up to 450x450 µm. Images were acquired either at 23 Hz in multiplane mode to acquire 4 distinct places with 50µm depth difference between planes. Laser power reaching the sample was between 80 and 120 mW. On mice with a cranial window over PPC, we performed calcium imaging using another custom two-photon microscope, equipped with a resonant scanner and a pulsed laser (Spectra-Physics, California, USA) set at 920 nm. We used the same 16x Nikon CFI LWD water dipping objective (MRP07220), which provided a field of view up to 1050x1050 µm in a single plane. Images were acquired at 30 Hz. Laser power reaching the samples was between 80 and 120 mW.

For every new session on a previously imaged animal, the field of view was changed horizontally or in depth compared to previous sessions to avoid targeting largely overlapping populations of neurons between recordings.

### Local Field Potential recordings

Local field potentials were recorded through a FPGA acquisition board from OpenEphys connected to a RHD 16-channel recording headstage from Intan plugged into an EIB-16, that was embedded on the head of the animal for MOs implanted mice, or linked to the 8 pins implant with a custom adapter for PPC implanted mice. Signals were high-pass filtered at 0.1 Hz and recorded at 1250 Hz.

### Sleep-scoring procedure

Animal vigilance state was classified by a two-step automatic algorithm described and previously validated in Bagur et al., 2018^[35]^. In the first step, the high-frequency band (50-300 Hz) power in the EMG was used to distinguish wakefulness from sleep. The instantaneous power of the corresponding frequency-band was computed as the Hilbert transform of the filtered signal, and smoothed using a 3 s sliding window. The distribution of these values were fit to a mixture of two Gaussian distributions normalized to each having an area of one, so that the intersection of these two distributions is used as a threshold to separate wakefulness and sleep independently from sleep to wake quantity ratio. Values below the threshold were classified as sleep while values above were classified as wakefulness. In a second step, LFP signal from the Hpc during sleep periods only was filtered in the Delta band (2-5 Hz) and the Theta band (5-10 Hz) and their respective instantaneous power was computed as their Hilbert transform and smoothed using a 2s sliding window. A single normal distribution was fit to the distribution of the ratio of Theta / Delta power. The NREM/REM threshold was placed at the point where the fit explained less than 50% of the data, values below the threshold were classified as NREM sleep while values above were classified as REM sleep. Periods of NREM and REM sleep shorter than 3s were merged into the surrounding periods to avoid artificially short epochs.

### Experimental protocol and acoustic stimulation

After the post-surgery recovery period, mice had their LFP signals recorded in freely-moving conditions in a 35 x 18 cm home-cage with litter and food pellets, for 6 to 8 h during two consecutive days to quantify sleep quantity. Then, mice were habituated to head-fixation for progressively increasing durations (from 20 min to 4 h) over two weeks on a 15cm diameter toy horizontal running wheel which allowed free locomotion of the animal, and was also covered with litter to absorb urine and feces. LFP signals were recorded during habituation sessions.

When an animal was sufficiently habituated to head-fixation to fall asleep and display REM sleep, it was used for imaging sessions. The activity of neurons in MOs or PPC was recorded with two-photon calcium imaging through the cranial window, and LFP signals were recorded to monitor the vigilance state of the animal. In 6 of the 7 animals recorded in PPC, movements of their right eye was recorded with a USB CMOS monochromatic infra-red camera at 60 frames per second. The recording was split into 75 (for PPC implanted mice) to 100 (for MOs implanted mice) blocks of two minutes with either silence or sounds. 50 sounds stimulation blocks alternated with silence blocks randomly to sample spontaneous and sound-evoked activity during wake and sleep throughout the session. Within a stimulation block, all sound stimuli were presented once in a randomized order. Each sound was 450 to 500 ms long, and sound onsets were separated either by a constant 2 s interval (for MOs implanted mice) or a random 1.5 to 3 s interval (for PPC implanted mice) within the block. Sounds were delivered at 192 kHz with a NI-PCI-6221 card (National Instrument) driven by a custom Matlab software through an amplifier and high-frequency loudspeakers (SA1 and MF1-S, Tucker-Davis Technologies). Sounds were calibrated in intensity at the location of the mouse ear using a probe microphone (Bruel & Kjaer).

The sound stimuli consisted of a collection of 60 predefined sounds divided into six groups: four pure tones (6, 8, 12, and 25 kHz), four frequency-modulated sounds (4–16, 4–25 kHz, upward and downward modulations), four ramping amplitude modulation sounds (8 and 12 kHz), four sinusoidal amplitude modulation sounds (sinusoidal modulation at 20 and 80 Hz, for two carrier frequencies of 8 kHz and 12 kHz), ten complex sounds, and white noises and derivatives (raw white noise, ramping up and down, filtered in the 6.4 to 19 kHZ and 8.6 to 12 kHz band, filtered around 12 and 25 kHz and ramping up and down, and filtered in the 13 to 24 kHz band with amplitude sinusoidal modulation at 40 Hz), similarly as in Muller, et al., 2025 ^[17]^. All sounds (except for sinusoidal and ramping sounds) were played at “low” intensity (50 or 60 dB SPL) and “high” intensity (70 or 80 dB SPL).

### Histology and staining

After recordings were performed, animals were sacrificed with CO2 asphyxia. Brains were extracted and stored in PFA 4% solution for 1 to 7 days at 4°C. The brains were sliced into 70µm sections with a vibratome (reference vibratome), then were stained with DAPI (5µg/ml), and mounted on a microscope slide with mounting medium (FluorSave, Calbiochem). Images were taken with a confocal fluorescence microscope (Zeiss LSM 900) with a 465 nm filter tuned to DAPI staining and a 517 nm filter tuned to GFP. Images taken on the same slide were stitched together. Color channels were merged into a single image for display.

### Data analysis

#### Calcium signal processing

Data analysis was performed using Python and MATLAB scripts. Artifacts related to horizontal movements were corrected frame by frame using rigid and non-rigid body registration. ROI were identified by applying Singular Value Decomposition (SVD) on the movie and finding peaks in the components, and were then cured manually. Registration and ROI identification were performed using the Suite2P algorithm^[62]^. Neuropil contamination was subtracted by applying the following equation : *F_corrected_*(*t*) = *F_measured_*(*t*) − 0. 7*F_neuropil_*(*t*) to each ROI, where *F* is the fluorescence and *t* is time. These corrected traces were deconvolved using the MLSpike algorithm^[63]^ to estimate the putative timing of spikes trains underlying the recorded fluorescence. A time constant of calcium transient τ = 2s, and polynomial coefficients [p_2_,p_3_] = [0.73, -0.05] have been chosen in accordance with the published estimations for GCaMP6s dynamics^[63]^. Unitary spike coefficient and coefficient adjusting for baseline drift compensation were estimated to best fit the descending slope of experimental calcium spikes as well as the fluctuation of the baseline fluorescence. The number of spikes was then counted for each neuron within time bins corresponding to frames acquired by the microscope (see *Two-photon imaging* section), and this spike count was smoothed by convolution with a Gaussian kernel (std = 50ms, if not stated otherwise).

#### Eye pupil recordings processing

To track pupillary dynamics in eye recordings of animals, because the light from the imaging laser scattering through the animals’ brain made the pupil appear white on the camera images, we reversed the black and white scale of the image so that the pupil appeared darker than the sclera. Pupillary dynamics parameters such as the area, and the horizontal and vertical position of the center of the pupil were then extracted from the movies with Facemap ^[64,65]^.

#### Stimulus decoding classifiers

Linear Support Vector Classifiers (LinearSVC) were trained to decode stimulus from neural activity. For each recording session, classifiers were fed with the population responses vectors to sound stimuli. Population response vectors were computed by concatenating the response of every neuron recorded in the session to each sound presented during the experiment. Responses were averaged in time over stimulus presentation and the following 250 ms to take into account responses to sound offset. For each session, classifiers were trained with a stratified 5-fold cross-validation procedure : the dataset was randomly split in 5 non overlapping groups with the same number of stimuli and comparable proportion of each stimulus type. The classifier was trained on 4 of the groups and accuracy was tested on the remaining group. The procedure was repeated so that each group plays the role of the test set once. Accuracy of the classifier was computed as the weighted F1 score across stimuli in the test sets. The number of sound presentations were equalized between wake and NREM sleep conditions to ensure that observed differences in performance of the classifiers would not depend on the size of the training dataset between the two conditions.

#### Sound responses reproducibility

To examine the trial-to-trial similarity of population response patterns, we computed the correlation of every pair of single-trial population response vectors for the same sound. The average value from all pairs was taken as the reproducibility level of the population response to that sound. A random permutation of neuron identity within the response vectors allowed to generate a distribution of trial-to-trial correlations expected from random responses with similar statistics, which average was used as a chance level.

#### Representation Similarity Analysis

To assess the level of similarity between neuronal patterns of responses or EMG responses to different sound stimuli, we implemented an estimation of the Pearson correlation coefficient that allows to display inter-trial variability. The level of similarity between two neuronal patterns was computed as :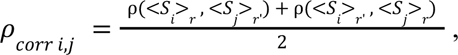 where *ρ* denotes the Pearson correlation coefficient, *<S_i_ >_r_* is the response pattern to sound *i* averaged over trials from the ensemble *r*. The ensembles *r* and *r’* randomly split the dataset in two halves with equal number of occurrences of each stimulus type. The resulting similarity matrices are not symmetrical, and their diagonal represents the level of inter-trial constancy of responses for each sound instead of being equal to 1.

#### Sound responsive neurons selection

To test whether the sampling of non-auditory neurons was biasing certain of our analyses, we also restricted the population to auditory responsive neurons. We tried three different criteria to define neurons as auditory responsive. 1) We defined a neuron responsive based on the reproducibility of the time course of its responses to sounds smoothed with a gaussian kernel with a 50ms standard deviation. We computed reproducibility as the inter-trial correlation of the time responses to a given sound. Neurons were selected when the average reproducibility to at least one sound was over 0.8. 2) Same as the criterion 1) but neuronal traces were smoothed with a gaussian filter with a standard deviation of 100 ms instead. 3) Neurons were defined responsive when their trial averaged response to at least one sound was significantly above their baseline activity 50 ms before sound onset. Statistical significance was evaluated with a Mann-Whitney rank test with Bonferroni correction to account for the multiplicity of tests due to the multiplicity of sounds.

#### Dimensionality of neuronal activity subspaces

To assess the dimensionality of neuronal activity subspaces we performed PCA on the time series of simultaneously recorded neurons during a specific condition (spontaneous activity recorded during blocks of silence, sound-evoked activity during sound presentations time, in wakefulness, NREM sleep, and isoflurane induced anesthesia). The time series were z-scored over the whole recording session. In order to estimate the dimensionality of each activity space, we estimated the number of principal components that explained more variance than chance.

The time series were split into 5 equal blocks of continuous activity for cross-validation: principal components were estimated using 4 of the blocks (train set) and the remaining block (test set) was projected onto these components to compute the variance they capture : *Var*(*X_test_V_train_V_train_^T^*), with *X_test_* the time series from the test set, and *V_train_* the component matrix of the train set. The procedure was repeated 5 times so that each set was used as the test set once, and the average variance ratio captured in the test sets per component was defined as the cross-validated PC scree plot. A chance level was computed in the same fashion except that the test set was circularly shuffled 20 times in the time dimension independently for each neuron to break temporal relationships between neurons. The 95th percentile of this new variance ratio captured per component distribution was kept as the chance level. The dimensionality of an activity space was defined as the number of components for which the captured variance remains above this chance level, as visualized using scree plots (**Extended Data Fig. 4a**).

#### Neuronal activity subspaces comparison

To determine whether neuronal activity across different conditions (wake, NREM sleep, spontaneous activity, sound-evoked activity) span similar dimensions in the neural state space we computed subspace inclusion indices for each pair of conditions for each recording session. Intuitively, the inclusion index captures how much of the source neuronal activity variance is captured by the principal components derived from a reference neuronal activity. We defined dimensions of the reference subspace as the ensemble of its first *n_ref_* principal components *V_ref_*, *n_ref_* being the previously computed dimensionality of that subspace. The percentage of variance in another time series *X_source_* that can be explained by dimensions of the reference subspace is the fraction of variance accounted for: 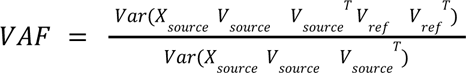 with *V_source_* the matrix of the first *n_source_* principal components of *X_source_*. The fraction of variance *VAF_chance_* expected to be captured by chance from neuronal activity with similar firing rate statistics but no specific relationship between neurons is calculated with *X_source_* being the sound-evoked activity circularly shuffled in time independently for each neuron. We also defined an upper bound level of subspace inclusion to be expected *VAF_max_* given the ability of the reference subspace to explain reference neuronal activity as 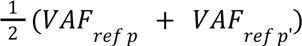 when *X_source_* is respectively the neuronal activity of a pseudo-random half *p* or *p’* of the reference neuronal activity samples. The level of inclusion of sound-evoked activity in the spontaneous activity subspace *%Var_projected_* is obtained when *X_source_* is the time series of neuronal activity during sound stimulus presentation (sound-evoked activity). The inclusion index was computed as 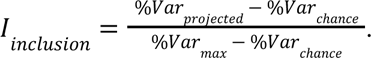

#### Linear regression of behavior variables onto neuronal activity

To examine the contribution of animal behavior onto neuronal activity we performed a linear regression of several behavioral variables onto single neuron traces. The envelope of the EMG signal filtered between 50 and 300 Hz was smoothed with a gaussian filter with a standard deviation of 200 ms. When available, pupil area, horizontal and vertical position of pupil center of mass, and their respective velocity computed as their derivative in time constituted our pupillary dynamics parameters. The smoothed EMG power signal, together with pupillary dynamics parameters when available, were linearly interpolated to match the temporality of the neuronal activity signal. Because the temporal relationship between animal behavior and MOs and PPC neuronal activity is unknown, we bidirectionally shifted the resulting signals bin per bin from 0 to ±300 ms to allow the linear models to integrate them in this short window. All shifted traces of each behavioral parameter were then used as features to predict neuronal activity. Non-regularized linear regression models were trained with the least squares methods to fit each neuron’s activity trace with our ensemble of behavioral parameters. We assessed prediction accuracy of the models with the determination coefficient *R*².

#### Quantification and statistical analysis

All quantification and statistical analyses were performed with custom Python scripts. Statistical assessment was based on non-parametric tests reported in the text or in figure legends together with the number of samples used for the test and the nature of the sample (number of neurons, recording sessions or mice). Unless otherwise mentioned, false positive rates below 0.05 were considered significant. In all analyses, all animals who underwent a particular protocol in the study were included.

## Resource availability

## Acknowledgements

We acknowledge the support of the Fondation pour l’Audition to the Institut de l’Audition.

We acknowledge the support of the following funding sources:

Fondation pour l’Audition, RD-2023-1 (BB), FPA IDA02 (BB) and APA 2016-03 (BB),

European Research Council, ERC CoG 770841 DEEPEN (BB)

Agence Nationale pour la Recherche, AudioDream (BB), France 2030 program, ANR-23-IAHU-0003 (BB)

## Authors contribution

Conceptualization: AM, BB

Methodology: AM, BB

Investigation: AM, JJ

Data curation: AM

Formal analysis: AM, JJ

Supervision: BB

Project administration: BB

Funding acquisition: BB

Software: AM, JJ

Visualization: AM

Validation: AM, BB

Writing-original draft: AM, BB

## Supplementary figures

**Figure S1:**
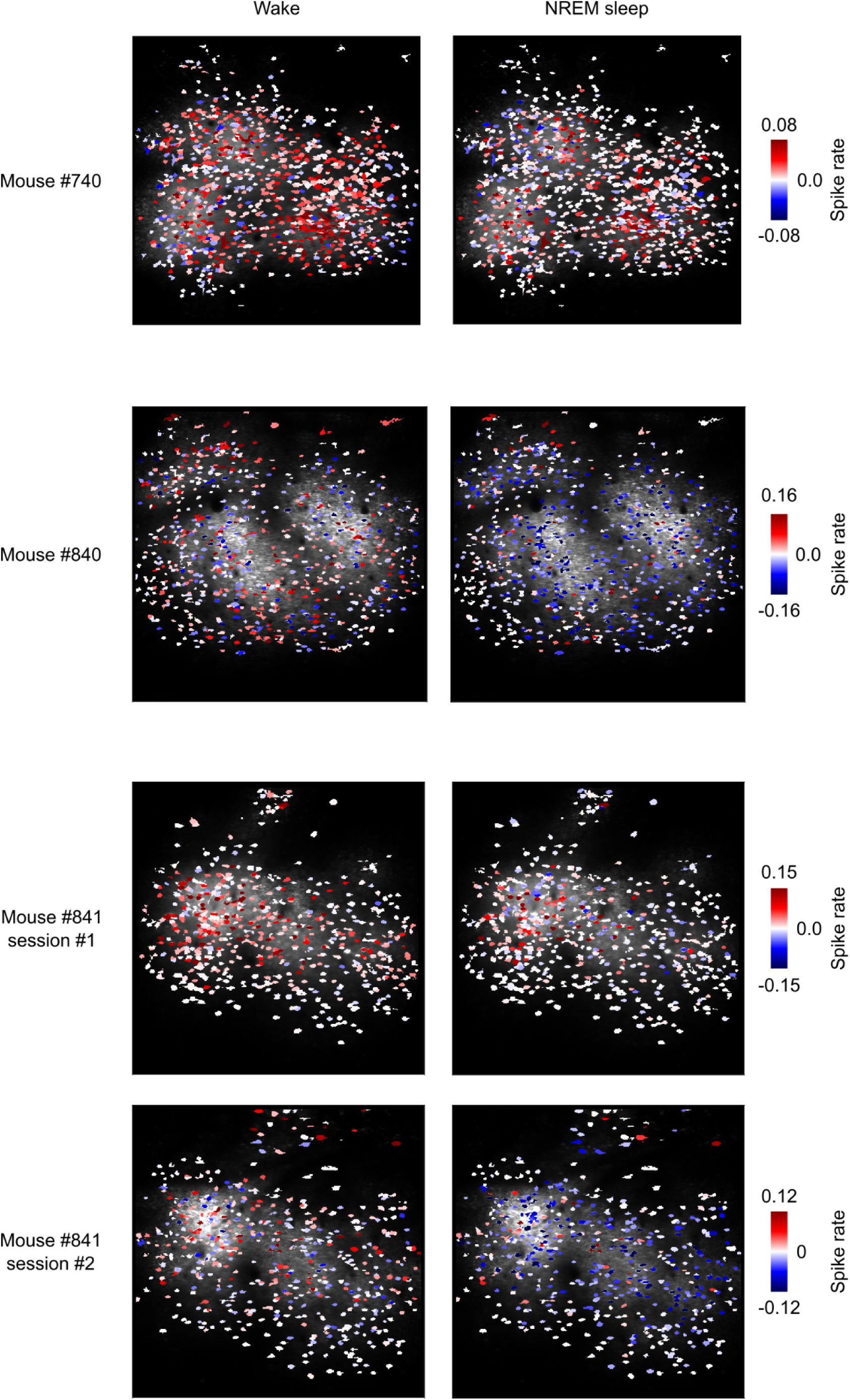
PPC neuron response signs are not related to their topographical organization on the cortical plane. Superposition of neurons’ location in the field-of-view with their average sound-evoked response levels during wakefulness (left) and NREM sleep (right) displayed as color for example recordings. Notice that positively and negatively responding neurons during NREM sleep are not spatially organized.

**Figure S2:**
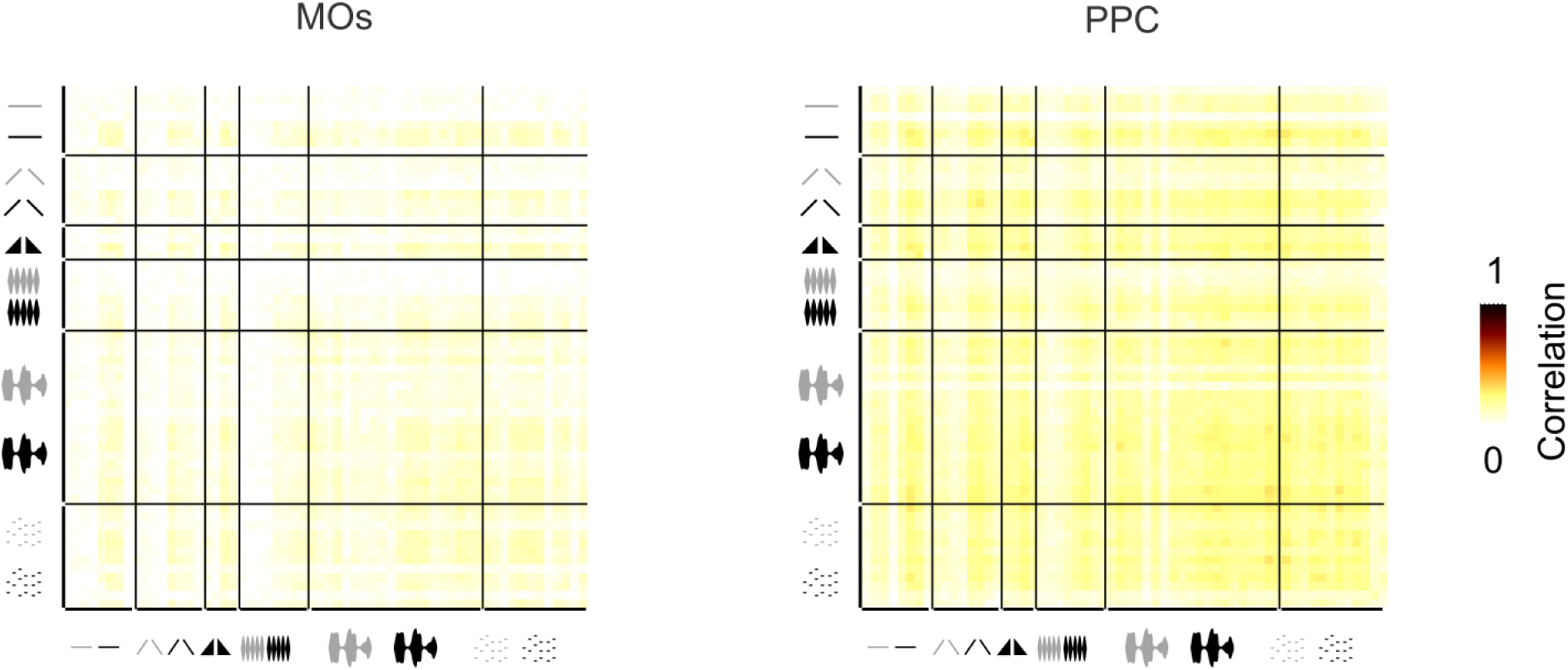
Similarity matrices of neuronal population sound responses during NREM sleep in MOs and PPC.

**Figure S3:**
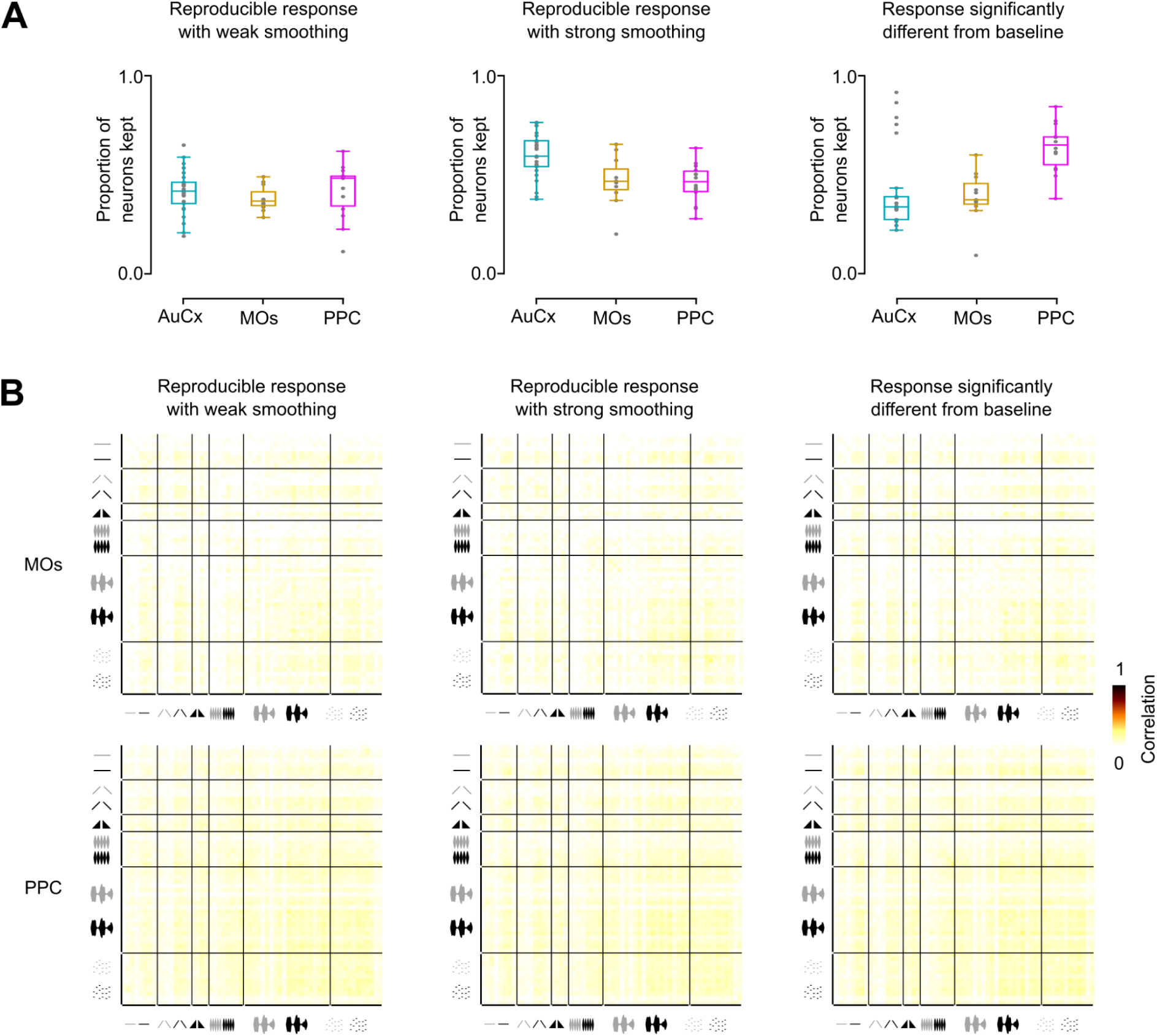
Structured representation of sounds in MOs and PPC remain absent in subsets of sound-responsive neurons. **A)** Fraction of neurons kept in AuCx, MOs, and PPC datasets after applying one of the 3 selection methods for sound-responsive neurons. **B)** Similarity matrices of neuronal population sound-evoked responses in MOs and PPC when population is restricted to neurons defined as responsive according to each of our three different selection criteria.

**Figure S4:**
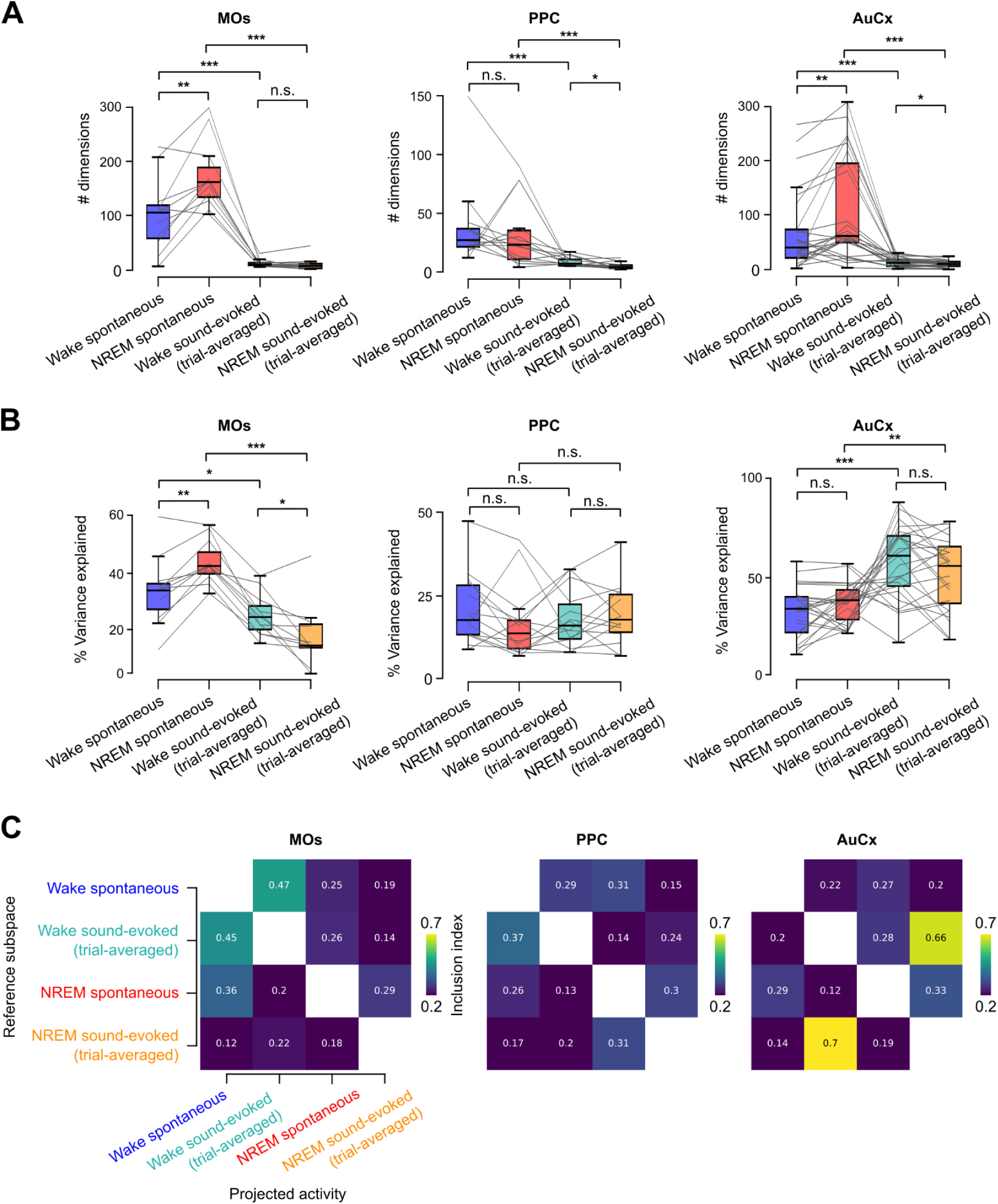
The similarity between spontaneous and sound-evoked activity in MOs and PPC is explained by trial to trial spontaneous activity contamination rather than systematic spontaneous-like responses. **A)** Number of components defining the subspace of significant co-activity between neurons for each condition : spontaneous activity, trial-averaged sound-evoked activity, in wakefulness and NREM sleep. The trial-averaged sound-evoked activity subspace needed as few as a dozen of components to be described in the three recorded structures. **B)** Amount of variance captured in the defined subspaces. About 20% of the total variance of trial-averaged sound-evoked activity in MOs and PPC was encompassed by their respective subspace, whereas more than 50% was captured in AuCx. **C)** Subspace inclusion matrices recapitulating how neuronal activity subspaces are included into others for all pairs of conditions in MOs (left), PPC (middle), and AuCx (right).

